# Dataset linking agricultural management to soil biotic and abiotic properties based on 951 Dutch soil samples

**DOI:** 10.64898/2026.12.18.775065

**Authors:** Giulia Vultaggio, Abraham L. van Eijnatten, Merlijn Schram, Ruchen Tian, Luis Felipe Guandalin Zagatto, Freddy ten Hooven, Elise Hogeveen, Teun van Lent, E.R. Jasper Wubs, Paul L.E. Bodelier, Justine Lejoly, Kyle Mason-Jones, Basten L. Snoek, Wim H. van der Putten, G.F. (Ciska) Veen

## Abstract

Soil biodiversity is essential for soil functioning, however it is increasingly threatened by the current agricultural focus on continuously increasing crop yields. Supporting soil organisms and soil functioning while maintaining primary productivity requires a better understanding of the intricate relationship between soil biotic and abiotic properties, and agricultural management. This dataset contains soil biotic and abiotic properties and associated management from 951 soil samples across 315 fields in the Netherlands, including 152 arable fields and 163 agricultural grasslands. Soil biotic data include phospholipid-fatty-acids as microbial biomass estimates, earthworms counts and biomass, nematode, microarthropods and enchytraeids counts, and amplicon sequencing data for bacteria (16S), fungi (ITS), protists (18S), and nematodes (18S). Measured abiotic properties include pH, organic and inorganic carbon, bioavailable nutrients, aluminum and iron oxides, bulk density, water holding capacity, and particle size distribution. Agricultural management data (fertilization, soil disturbance, crop rotation, grazing, and mowing) were collected through farmer interviews. This dataset can support coordinated soil monitoring initiatives such as the EU Soil Monitoring and Resilience Directive.

## Background and Summary

Soils perform many functions that underlie important ecosystem services, such as carbon storage, water purification and storage, regulation of nutrient cycling, and primary productivity^1,2^. These soil functions rely on highly diverse and complex communities of soil biota^3^. However, the application of intensive agricultural management practices aimed at increasing the production of food and feed can lead to loss of soil biodiversity^4,5^. As a result, intensively managed agricultural soils may lose their ability to contribute to important climate– and environment-regulating functions^6,7^. Developing an agricultural system able to support these regulating functions, while maintaining primary production, requires a better understanding of the relationships between abiotic soil properties, land management, soil biota, and soil functioning. Such knowledge is also essential to develop soil monitoring frameworks such as the recently adopted EU Soil Monitoring and Resilience Directive^8^.

Agricultural management influences multiple soil abiotic and biotic properties, yet generally only a few of these are investigated in any single study, rather than comprehensively assessed within the same soils and sites. Previous studies have often investigated the effects of specific agricultural practices on specific groups of soil biota^4^. However, different taxonomic groups of soil biota vary in size, dispersal ability, life-strategy, and niche preference, and can have specific responses to management^9^. Furthermore, on commercial farms, management practices are not applied in isolation. Instead, they are combined in management strategies, making it difficult to disentangle the effects of individual practices. In addition, the enormous complexity and heterogeneity of soils also adds to this challenge, making it difficult to extrapolate and apply local knowledge on a wider scale^10^. Even within the Netherlands, soils cover a large range of geological history and physicochemical properties, ranging from acidic sandy soils to river and marine clay, and to highly organic peat soils^11^. Such soil properties are strong drivers of soil biodiversity and need to be considered when studying the effects of management^12,13^.

The integration of measurements of abiotic and biotic soil properties, together with detailed information on agricultural management, is needed to develop management strategies that support soil biodiversity and functionality. Here, we present a dataset consisting of 951 soil samples, taken from 315 fields in the Netherlands, over a period of three years. In 2021, 363 samples were taken from grasslands. In 2022, 387 samples were taken from arable fields. In 2023, 129 samples were taken from grasslands, and 72 samples were taken from arable fields. The chosen fields proportionally represent the three major soil categories in the Netherlands (sand, clay and peat) and cover a range of soil acidity. Furthermore, the chosen fields cover a range of management intensities, and detailed management information was collected for each field. The sampling procedure was designed to cover a wide range of soil biota: prokaryotes, fungi, protists, nematodes, microarthropods, enchytraeids and earthworms. Sampling these important groups simultaneously allows us to study concurrent effects of agricultural management practices on a wide range of biota, as well as study potential interactions between taxonomic groups. Alongside biotic data, an extensive set of soil abiotic properties was measured for each soil sample.

## Methods

### 2.1 Study design and stratification

Data from pre-existing public databases were used to define the study design and to define where the samples would be taken, with the aim of producing a sampling frame that is both representative of nationwide variation and internationally comparable. Nine abiotic variables describing soil and climate were extracted from publicly available global GIS databases. Soil bulk density, cation exchange capacity, clay content, sand content, silt content, and pH in water were taken from SoilGrids v2.0 ^14^ (250 m resolution). The aridity index was taken from the CGIAR-CSI Global Aridity Index v2 dataset ^15^, temperature seasonality (BIO4) from WorldClim v2.1^16^ (30 arc-seconds resolution), and altitude from the SRTM 90 m digital elevation model v4.1^17^. Then, ten focal sampling units (hereafter strata) were defined by hierarchical clustering on these nine standardized abiotic variables. For the definition of the strata, a regular grid of points was generated over the Netherlands land surface at a spatial resolution of 0.01° (≈ 1 km²), and clipped to the GADM level-0 administrative boundary of the Netherlands. Grid cells overlying water bodies, urban areas, or otherwise lacking soil data in the underlying GIS layers were removed by listwise deletion of missing values, leaving 40117 cells used for clustering.

For each cell, the nine abiotic variables were standardized to zero mean and unit variance, and a Euclidean distance matrix was computed. Hierarchical clustering was applied with Ward’s minimum-variance criterion, and the dendrogram was cut at k = 10 clusters. The number of clusters was selected by scanning k = 2-20 and assessing the proportion of variance in the standardized variables explained by cluster membership, computed as 1 – SSᵣₑₛ/SSₜₒₜ from a multivariate ANOVA of the variables on cluster identity. k = 10 captured 71.7% of the total variance and was retained as a balance between within-cluster homogeneity and the operational constraint of sampling logistics. The cluster assignments were rasterized to the 0.01° grid, converted to polygons, and polygons sharing the same cluster identity were dissolved to produce the final stratum boundaries (Figure 2; Table 1). The whole procedure was implemented in R^18^ using the sp, raster, rgeos, vegan, and fastcluster packages^19–22^ (Müllner, 2025). The nine abiotic variables taken from public databases were used exclusively to define the sampling units and were not included in any further analyses.

**Figure 1.**
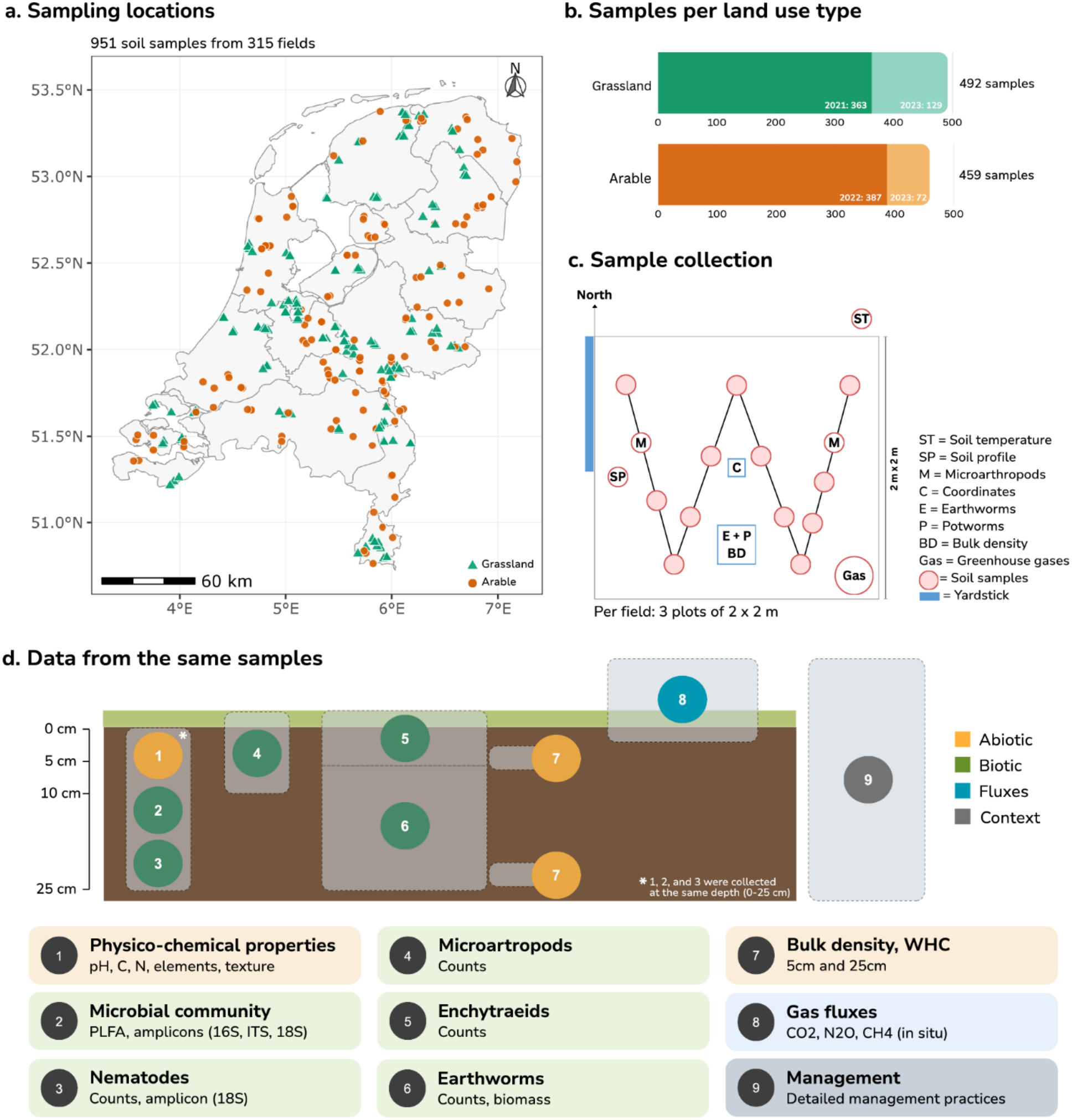
Graphical abstract showing **a**) distribution of the sampled fields, each point is one field, positioned at the mean coordinates of its three plots (green triangles represent grasslands and orange circles represent arable fields), b) number of samples collected per land use type and year, c) an overview of sampling design within a plot and d) the sampling depths and the measurements preformed on these samples (color indicates the type of information: orange color indicates abiotic measurements, green color represents biotic measurements, blue color indicates flux measurements and grey colors indicate field context information)

**Figure 2.**
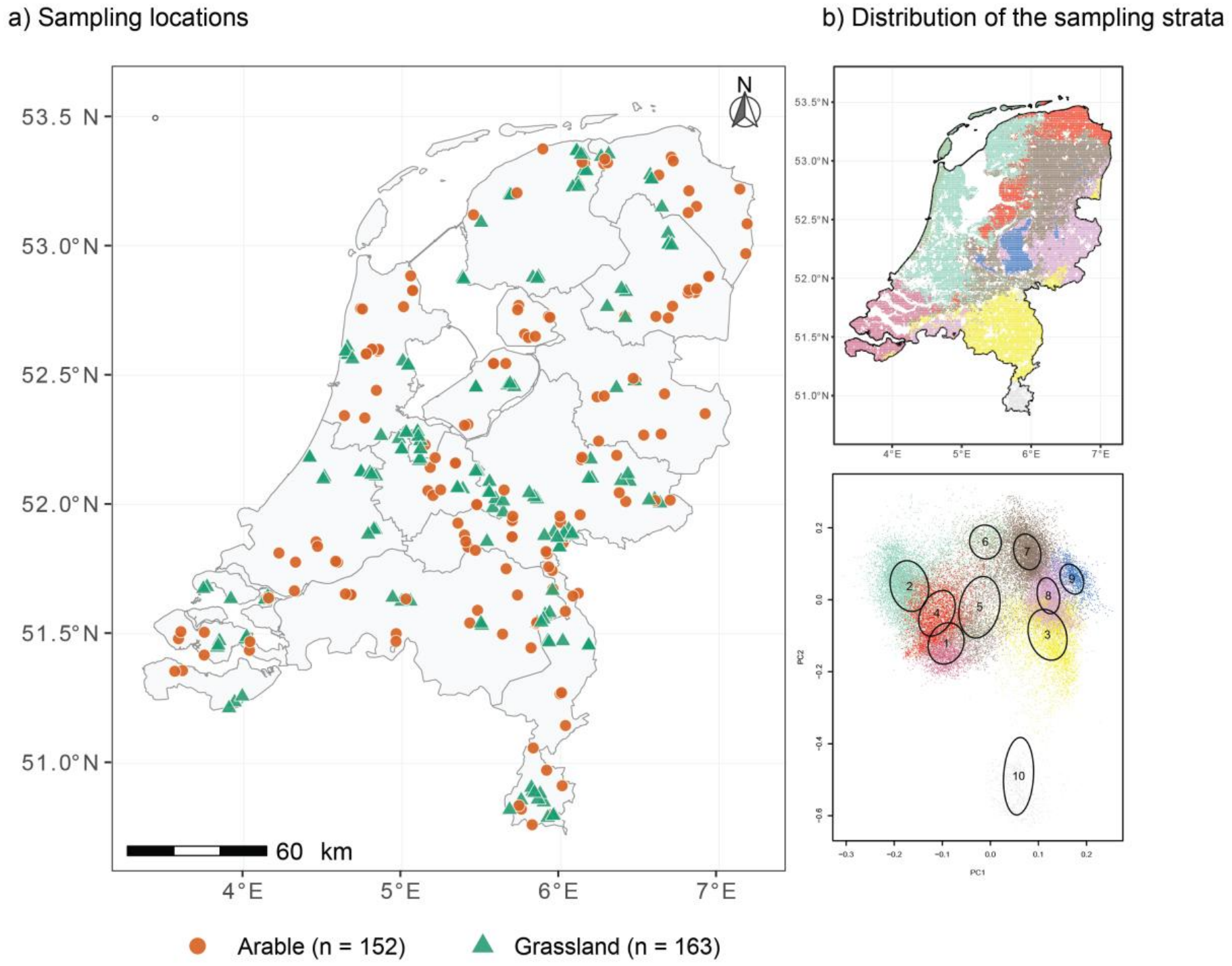
Delineation of the sampling areas across the Netherlands. **a**) Distribution of the sampled fields. Each point is one field, positioned at the mean coordinates of its three plots. b) Ten sampling strata across the Netherlands. Geographic distribution obtained by hierarchical clustering of 40117 grid cells on nine standardized abiotic variables describing soil and climate. Each cell is coloured by stratum. Detailed information on the strata can be seen on Table XXX.

**Table 1.** The ten sampling strata, with their geographic location, dominant soil parent material, texture class, and acidity class.

| **#** | **Geographic region** | **Soil parent material** | **Texture** | **Acidity** |
|---|---|---|---|---|
| 1 | Zeelandse Delta | Marine clay | Loam (clay loam) | Neutral |
| 2 | Veenweiden West NL | Peat (on clay) | Clay (clay loam) | Neutral |
| 3 | Oost Brabant | Sandy | Sand (loamy) | Acidic |
| 4 | Noord Groningen & IJsselmeerpolders | Marine clay | Clay (clay loam) | Neutral |
| 5 | Rivierengebied | River clay | Loam (clay loam) | Neutral |
| 6 | Duinen (dunes) | Sand | Sandy | Neutral |
| 7 | Drenthe | Sandy | Sand (loamy) | Acidic |
| 8 | Achterhoek, ZW Brabant | Sandy | Sand (loamy) | Acidic |
| 9 | Veluwe, Utrechtse Heuvelrug | Sand | Sandy | Acidic |
| 10 | South Limburg | Loess | Silt loam | Neutral |

Within each one of the ten strata, fields under grassland and arable management were selected to encompass different land use intensity classes pre-assigned by the landowners, who were asked whether they considered their farm intensively or extensively managed, based on their own experience. A total of 951 soil samples were collected from 315 fields during the 2021, 2022, and 2023 growing seasons. Sampling in three different years was necessary to accommodate the workload and to ensure that enough time would be allocated to the soil sampling and analyses. 363 samples were taken from grasslands in 2021. 387 samples were taken from arable fields in 2022. In 2023, 129 samples were taken from grasslands, and 72 samples were taken from arable fields. Field locations across the sampling area are shown in Figure 2.

### 2.2 Sample collection

In each selected field, three 2 × 2 m plots were established as independent within-field replicates. The field was first divided in three equal parts. In each of the three parts, the plot location was randomized by spinning a stick and dropping it horizontally. Then, the stick was thrown in the direction in which its tip pointed, and the place where it landed defined the southwest (bottom-left) corner of the plot. This process was repeated for the two other parts of the fields. The three plots in each field were also set to form a triangle between them, and the distance between each plot varied with the field size. Where the spinning-stick method was impractical because of field size or tall crops (e.g. maize), two adapted procedures were used. In fields with clear crop rows, a row was selected with a random-number generator, and the field was stratified into front, mid, and back thirds. Within the chosen row and third, the spinning-stick method was used to define the plot location. In very large fields without clear rows, three locations were pre-selected on satellite imagery using a randomized finger-pointing procedure with a second person calling stop without looking.

The geographic coordinates were recorded with a handheld GPS southwest corner of each plot. Soil temperature and electrical conductivity (measured with a WET-2 sensor (Delta-T Devices Ltd., UK) inserted next to the plot), air temperature (thermometer placed in the shade, off the ground), weather type (assessed by direct overhead observation of the sky), degree of cloud cover, vegetation cover (estimated visually as the percentage of the plot covered by vegetation), and angle of inclination were recorded. The angle of inclination, when present, was measured with a goniometer placed vertically, and its aspect was recorded with a compass while the observer stood at the lowest point of the slope (i.e., facing uphill).

All sub-samples within a plot were taken following a W-shaped pattern in the 2 × 2 m square, with the different soil sample types distributed along this pattern (Figure 3). Twelve sub-samples of topsoil were collected per plot to a depth of 25 cm using a 30 mm gouge auger, with sub-sampling points distributed along the W-shape. From each core, any vegetation was removed and the remaining soil was placed into a single labelled plastic bag per plot, so that the 12 sub-samples were pooled at the plot level to form one composite topsoil sample per plot. Contact between the sample and external surfaces (the bottom of the auger, the knife used to release soil from the auger, and the inside of the bag) was minimized to avoid mechanical disturbance, which is detrimental to nematode survival.

**Figure 3.**
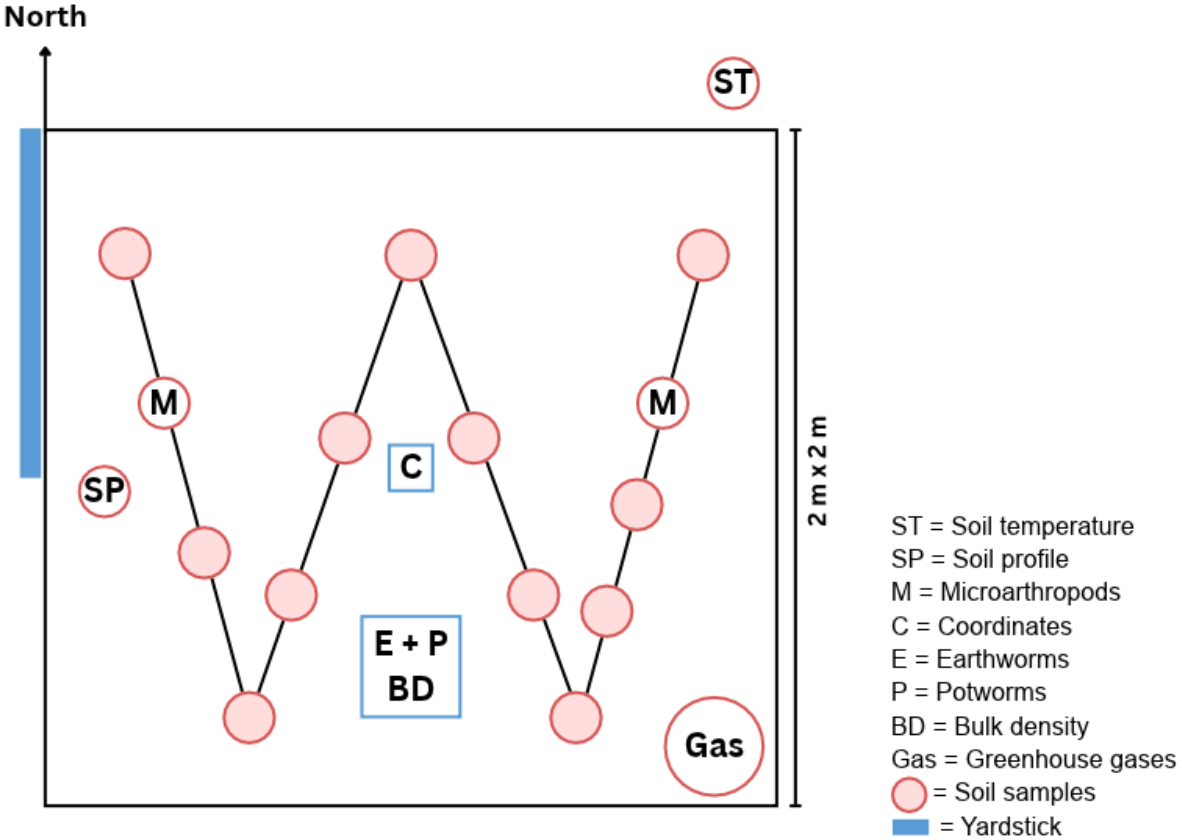
Representation of how the sampling was done in each plot.

On the east– and west side of each plot, a soil core was taken with a 100 mm Tullgren core cutter, to a depth of 10cm (Figure 3). Using a serrated knife, the top 6 cm of each core was taken and placed in a plastic bucket, vegetation-side up, to be used for microarthropod extraction. On the south side of each plot, a block of soil (20 cm wide, 20 cm long, and 25 cm deep) was dug out, and placed on a large plastic sheet. From this block, the top 5 cm was removed with a serrated knife and gently mixed, and any vegetation was removed. Any earthworms present in this soil slice were hand-picked and collected in a 150 ml jar. Next, approximately 200 ml of this soil was placed in a labelled plastic bag, to be used for Enchytraeid extraction. All earthworms present in the remaining block of soil were also handpicked and placed in the 150 ml earthworm-jar. After counting earthworms, the jar was labelled, and then partially filled with 80% ethanol covering all earthworms. In the same pit where the block of soil was dug out, two bulk density cores were inserted into the soil using Eijkelkamp bulk density rings (model C53, 100 mL) at depth of 5 cm and 25 cm. The cores were carefully removed by digging them out and stored in a protected ring holder.

For the fields sampled in 2023, at the south-eastern corner of the plot, an air-tight static opaque PVC chamber was equipped for manual gas sampling (Bergh 2024) (Figure 3). Chambers were externally covered with reflective insulation foil to avoid temperature increase inside due to solar radiation. A battery-powered fan was installed inside each chamber to ensure air mixing and prevent gas stratification. The chamber included a PVC ring inserted 5 – 15 cm into the soil, to ensure no gas leakage from the bottom. A temperature logger (Tempmate M1) was set inside the chamber to record the internal temperature throughout the sampling periods. The first gas sample (t0) was taken immediately after fitting the chamber onto the ring, followed by subsequent samples at 20, 40, 60, 75 and 90 minutes. Gas was collected through a septum with a 60 mL gas-tight syringe and injected into nitrogen-fill exetainers. The gas samples were stored under room temperature until measurement, and all the other samples were stored in cool boxes with cooling elements immediately after collection, and to prevent cold injury to soil fauna, only the pooled topsoil bag was allowed direct contact with the cooling elements in the field cool box. At the end of the day, the soil samples were transferred either to a 4 °C cold room (Tullgren core, earthworms, enchytraeids, topsoil samples for nematode extraction) or to –20 °C (topsoil samples for DNA extraction) until processing. Samples were processed within five days.

In the laboratory, fresh topsoil was transferred from the bag into a 100 mL glass jar with minimum mechanical disturbance and reserved for nematode extraction. The remaining soil in the bag was sieved through a 5 mm mesh to remove stones, coarse roots, and debris. From the sieved soil, two 2 mL Eppendorf tubes and one 50 mL Falcon tube were filled per plot and immediately transferred to a –20 °C freezer until DNA extraction. Soil for PLFA analyses was stored in the –20 °C freezer until freeze-drying, after which they were returned to the –20 °C freezer until extraction. Additionally, 200 g of sieved topsoil was transferred to a bag and dried at 40 °C in a drying oven until constant mass, then stored at room temperature until chemical and physical analysis.

### 2.3 Soil chemical and physical analyses

#### 2.3.1 Sample preparation

Soil chemical and physical analyses were performed on 200 g of sieved and oven-dried at 40°C topsoil following the standard operating protocols of the NIOO-KNAW chemistry laboratory. For elemental and C-N analyses, an aliquot was ball-milled to a fine powder. For particle-size analysis, the dried sample was passed through a 2 mm sieve to remove coarse plant residues, roots, and stones. Ground samples were stored in tightly closed containers at room temperature, protected from moisture and direct sunlight.

#### 2.3.2 Soil moisture, water holding capacity, organic matter, and bulk density

Soil moisture was determined gravimetrically by drying around 10 g of fresh soil at 105°C overnight (≥ 16 hours) in the oven, and loss on ignition (LOI) was used to determine soil organic matter (SOM) content by combusting the dried soil at 550°C for 3 h. For the determination of the soil water holding capacity (WHC)^23^ and bulk density, the bulk density rings with soil were saturated with water for 4-6 hours, then the rings were allowed to drain for 24 h and weighed to obtain the wet mass. Cores were then dried in the oven at 105°C for 24 h to obtain dry mass. WHC was calculated as the mass of water retained after drainage relative to the dry soil mass, and bulk density was calculated as dry soil mass divided by the ring volume.

#### 2.3.3 pH, bioavailable elements and oxalate-extractable aluminium and iron

Soil pH was measured using 10 g of oven-dried soil mixed with 25 mL demineralized water (1:2.5, w/v). Suspensions were shaken for 2 h at 250 rpm and the pH was measured using a calibrated glass electrode. Concentrations of available aluminium (Al), cobalt (Co), copper (Cu), iron (Fe), potassium (K), magnesium (Mg), manganese (Mn), sodium (Na), nickel (Ni), phosphorus (P), sulphur (S) and zinc (Zn) in the soil solution were estimated by extraction with 0.01 M calcium chloride ^24^. Briefly, 3 g of dried, ground soil was weighed into a 50 mL polypropylene centrifuge tube, the exact mass was recorded, and 30 mL of 0.01 M CaCl₂ solution (1.47 g CaCl₂·2H₂O dissolved in 1 L of demineralized water) was added by dispenser. Tubes were shaken horizontally at 250 rpm for 2 h at room temperature, then centrifuged at 3000 rpm for 10 min. A subsample of the supernatant was filtered through a Whatman Puradisc Aqua 30 syringe filter (cellulose acetate membrane) into a 15 mL polypropylene tube. For inductively coupled plasma-optical emission spectrometry (iCA 7000 Plus Series ICP-OES, Thermo Scientific) measurement, 12.87 mL of filtered extract was transferred to a fresh 15 mL tube and acidified with 130 µL concentrated HNO₃ (69%), giving a final acid concentration of approximately 1% v/v. Each analytical batch included two quality control (QC) samples and at least two CaCl_2_ blanks. Raw elemental concentrations were blank-corrected by subtracting the mean concentration of the corresponding CaCl_2_ blanks within each batch. Any resulting negative values were set to zero.

Oxalate-extractable aluminum and iron were extracted with a solution of ammonium oxalate and oxalic acid ^25^. Briefly, an extractant solution was prepared by mixing 1800 mL of 0.2M ammonium oxalate and 1350 mL of 0.2M of oxalic acid in a dark glass bottle. Next, 1 g of dried soil and 20 mL of extractant solution were shaken horizontally for 2 hours at 250 rpm in 50 mL light-proof (polypropylene) tubes. The tubes were then centrifuged at 4500 rpm for 10 min. The supernatant was filtered through a pre-washed 85 mm Whatman Grade 1 filter (cellulose acetate membrane) into a 15 mL polypropylene tube in a darkened fume hood. For ICP-OES, 100 µL of filtered extract was transferred to a fresh 15 mL light-proof tube and acidified with 130 µL concentrated HNO₃ (69%). Acidified extracts from both calcium chloride extraction and ammonium oxalate extraction were stored at 4°C for maximum four days before analysis. Elemental concentrations were converted from mg/L to mg/kg dry soil using the equation C = (c × d × v)/ w, where C is the element concentration is dry soil (mg/kg), c is the blank-corrected element concentration in the extract (mg/L), d is the dilution factor calculated as the ratio of the final volume after nitric acid addition (15 mL) to the original exact volume (12.87 mL), v is the volume of CaCl_2_ extraction solution (30 mL), and w is the dry weight of the extracted soil (g).

#### 2.3.4 Soil total carbon, organic carbon, inorganic carbon and total nitrogen

Soil total carbon and total nitrogen were determined by the micro-Dumas combustion method using a Flash EA 1112 elemental analyzer (Thermo Scientific). Approximately 5-6 mg of dried, ball-milled soil was weighed into a tin capsule (7.5 × 6 mm, ultra-light weight, Elemental Microanalysis) and folded into a compact, leakage-free spheroid. Each capsule was flash-combusted in pure oxygen at approximately 950 °C in the presence of a copper-oxide catalyst. The combustion products were carried in a helium stream through a reduction tube, a water trap, and a chromatographic column that separated N₂ and CO₂, which were quantified sequentially by a thermal-conductivity detector. The instrument was calibrated against L-aspartic acid standards bracketing the expected sample N range, and samples expected to contain less than 8 µg N were re-run at higher sample mass with adjusted oxygen dose to ensure the N detection limit was not approached.

Soil organic carbon quantification protocol differed based on the absence or presence of soil inorganic carbon. Soils were classified as containing inorganic carbon if they responded with effervescence (bubbling or fizzing) following the addition of a few drops of 10% HCl^26^, or if their pH was higher than 6.5^27^. In case of the absence of soil inorganic carbon, soil organic carbon was assumed to be equal to total carbon. When soil inorganic carbon was present, it was removed with aqueous acid^28^ prior to soil organic carbon quantification. To do this, approximately 15-20 mg of dried, ball-milled mineral soil were weighed into a silver capsule (8 × 5 mm, Elemental Microanalysis) and placed in a 96-wells micro-titer plate. Next, 40 µL of 10% HCl solution were added to each capsule and the plate was placed in a desiccator overnight. The following day, an additional 40 µL of 10% HCl solution were added to each capsule, after which the plates were placed in a desiccator for 4 hours, and then oven-dried at 60°C for 4 hours. The oven-dried silver capsules were placed inside tin capsules (7.5 × 6 mm, ultra-light weight, Elemental Microanalysis) and folded. The capsules were then place in a Flash EA 1112 elemental analyzer (Thermo Scientific) for soil organic carbon quantification. Each capsule was flash-combusted in pure oxygen at approximately 980 °C in the presence of a copper-oxide catalyst. Finally, inorganic carbon was calculated as the difference between total carbon and soil organic carbon.

#### 2.3.5 Particle size analysis

Soil particle size was estimated through laser diffractometry with a Mastersizer3000 (Malvern Panalytical) coupled to a HydroLV (Malvern Panalytical) dispersion unit^29^. Soil was added to the dispersion unit filled with demineralized water until the obscuration detector reached 8% for samples consisting of mostly primary soil particles, 5% for samples consisting of a mixture of primary particles and aggregates and 2% for mostly aggregates. The sample was dispersed for 3 minutes at 50% sonication, with obscuration levels maintained between 10% and 25%. If the obscuration levels fell out of this range, the sample was remeasured. After successful sonication, the sample was pumped through the Mastersizer3000 optical bench, where a laser beam passed through the dispersed sample and the intensity of the scattered light was measured. The measurement time was set to 20s for the red laser, and 10s for the blue LED light source.

Particle size results were derived from volume-based distributions. The “Mastersizer – v3.81” software was used for data processing with optical parameters set for “non-spherical” particle types and analysis model “general purpose”. The “Mie theory” mathematical model was used to convert the measurement of the angular distribution of the scattered light intensity to the particle size of the samples, using a refractive index of 1,52 and absorption coefficient of 0,1.

Standard particle size interpretation suggests that particles smaller than 2 µm are classified as clay, particles between 2 µm and 63 µm are classified as silt, and particles larger than 63 µm are classified as sand. However, soil components such as soil organic matter, salts, carbonates, and iron oxides can influence the particle-size distribution, and therefore soil classification. Yet, particle-size distribution estimation through laser diffractometry does not yet have a standard for soil preparation. The measured samples did not undergo any pretreatment to remove soil organic matter. As this could lead to an underestimation of clay and silt content, the clay-silt and silt-sand boundaries were modified to 6.6 µm and 60.3 µm as is suggested by Mako et al. (2017)^30^. Because high SOM content may bias texture assessment, samples with SOM content above 15% were excluded from this analysis. Fields were classified by USDA soil texture class using the measured clay, sand, and silt fractions. Classification was performed with the TT.points.in.classes() function in the soiltexture package^31^. Soils with soil organic matter SOM content above 15% were classified separately as “high SOM.”

### 2.4 Phospholipid fatty acid analysis

Bacterial and fungal biomass were quantified by phospholipid fatty acid (PLFA) analysis according to the NIOO standard operating protocol. Total lipids were extracted from 2 g freeze-dried soil by a modified Bligh-Dyer procedure ^32^ (White et al., 1979). Each sample was extracted with a chloroform-methanol-citrate buffer mixture (1:2:0.8 by volume, citrate buffer 0.15 M, pH 4.0), shaken for 1.5 h, and centrifuged. The pellet was re-extracted once and the supernatants were combined. The weight of the supernatant was recorded to calculate the recovery of Bligh and Dyer solution. The phases were then separated by adding chloroform and citrate buffer, and the lower chloroform phase, containing the total lipids, was retained.

The total lipid extract was evaporated to dryness and fractionated on a silica solid-phase extraction column (SPE Bond Elut 1CC, LRC-SI) into neutral, glyco-, and polar phospholipids by sequential elution with chloroform, acetone, and methanol. The methanol phospholipid fraction was retained for PLFA. The phospholipid fraction was subjected to mild alkaline transmethylation (0.2 M KOH in methanol, 37 °C) to convert the fatty acids to fatty acid methyl esters (FAMEs), which were recovered into hexane. Nonadecanoic acid methyl ester (19:0) was added before transmethylation and dodecanoic acid methyl ester (12:0) after, as internal standards. FAMEs were quantified using Nonadecanoic acid (19:0) by gas chromatography with flame-ionization detection (GC-FID) (Agilent 7890A; HP-5 capillary column) and identified against reference FAME mix C4-C24 and bacterial acid methyl ester (BAME) standard mixtures and an equivalent-chain-length reference list. PLFA concentrations were corrected based on the recovery of the Bligh and Dyer solution to account for the proportion of the initial soil sample represented in the recovered extract. Final PLFA concentrations expressed in µg per gram of dry soil.

### 2.5 Nematode extraction, counts and DNA isolation

#### 2.5.1 Nematode extraction

Nematodes were extracted from the fresh-soil aliquot using the Oostenbrink elutriator method^33^. The elutriator funnel was filled with water to a fixed reference level, and the bottom water inflow was set to 1.2 L min⁻¹. The 100 mL soil sample was washed through a coarse top sieve into the funnel using a sprayer above the sieve, until the water level reached level 2. A few seconds later, the bottom inflow was reduced to 0.8 L min⁻¹ and the funnel was allowed to fill to level 3 by this slower inflow. While the funnel filled, a stack of four nematode-collection sieves (one of 75 µm and three of 45 µm mesh) was wetted to prevent pore clogging and placed under the side outlet. Once the funnel reached level 3, the side-outlet stopper was removed and the suspension was allowed to flow over the sieve stack, and the retained material was rinsed immediately into a settling tray, where it was left to settle for at least 5 min.

Two cotton-wool filters were then clamped into an extraction sieve, wetted, and inspected to ensure no air bubbles were trapped. The sieve was placed onto a plastic ring inside a transfer dish filled completely with water, and a watch-glass was laid on top. The settled suspension was decanted carefully through the watch-glass onto the filters. The final 300-500 mL was agitated and transferred quickly to ensure all nematodes were captured, and the settling tray and watch-glass were rinsed onto the filter with a gentle stream of water. The filter was allowed to drain until nearly dry and transferred to an extraction dish containing approximately 80 mL of water. The dish was covered and kept at room temperature for 48 h, during which live nematodes migrated from the filter into the surrounding water. After 48 h, the filter was lifted out, and the resulting nematode suspension was concentrated to 10 mL and fixed in 70% ethanol. Nematode samples were split into two subsamples. One subsample was used for counting and the other for DNA isolation.

#### 2.5.2 Nematode counts

The number of nematodes in each sample was determined by Antonie B.V. using image recognition and a deep-learning model. Images of nematodes were obtained by running the ethanol suspensions through a flow microscope at 40x total magnitude and a resolution of approximately 1.6um/px. The raw images of the flow cell were segmented using thresholding, cropping images into individual segmented objects. These segmented objects were then classified with a machine learning model consisting of a deep convolutional neural network. A subsection of 100 samples was separated and manually annotated, to verify the accuracy of the deep learning model. The model was originally trained on a dataset comprising of data from extractions of fresh soil samples and further fine-tuned on a small subset of the manually annotated samples. Based on the remainder of the annotated samples, the model was determined to have 94.2% precision and 95.8% recall.

#### 2.5.3 Nematode DNA isolation

Genomic DNA was subsequently isolated from the nematode suspensions using the DNeasy Blood & Tissue Kit (Qiagen Benelux B.V., Venlo, The Netherlands) with a lysozyme pre-treatment added before the standard kit protocol to improve lysis of the nematode cuticle and associated bacterial cells. A 400 µL aliquot of the nematode suspension was transferred to a 1.5 mL microcentrifuge tube and centrifuged at 300 × g for 5 min. The supernatant was removed as completely as possible without disturbing the pellet, the pellet was resuspended in 400 µL molecular-grade water (Milli-Q), and the centrifugation was repeated. The supernatant was again removed, and Milli-Q was added to a final volume of 200 µL. Twenty microliters of lysozyme (10 mg mL⁻¹) were added and mixed, and the sample was incubated at 37 °C with shaking at 900 rpm for 30 min in a thermomixer. After lysozyme digestion, 20 µL proteinase K and 200 µL Buffer AL were added, the sample was vortexed thoroughly to homogeneity, and it was incubated at 56 °C with shaking at 900 rpm for 30 min. Two hundred microliters of absolute ethanol (96-100%) were added and the sample was vortexed thoroughly. The mixture, including any precipitate, was transferred to a DNeasy Mini spin column in a 2 mL collection tube and centrifuged at 6000 × g for 1 min. The column was placed in a fresh tube, 500 µL Buffer AW1 was added, and the column was centrifuged at 6000 × g for 1 min. The column was placed in another fresh tube, 500 µL Buffer AW2 was added, and the column was centrifuged at 20000 × g for 3 min to dry the silica membrane.

DNA was eluted in two sequential steps. The column was placed in a clean 1.5 mL tube, 50 µL Buffer AE was pipetted directly onto the membrane, and after a brief equilibration at room temperature the column was centrifuged at 6000 × g for 1 min. The elution was then repeated into a fresh tube.

### 2.6 Soil DNA extraction, amplicon PCR, and processing sequences

Genomic DNA was extracted from nematodes as described in the section “2.5 Nematode extraction, counts and DNA isolation”. Total DNA for the bacterial, fungal, and protist communities was extracted from the frozen soil subsamples using the DNeasy PowerSoil Pro Kit (Qiagen Benelux B.V., Venlo, The Netherlands), following the manufacturer’s protocol. DNA quality and quantity were assessed with a NanoDrop One spectrophotometer (Thermo Scientific, Waltham, USA). Extracted DNA was sent to Génome Québec (Montréal, Canada) for amplicon library preparation and sequencing, targeting one marker region per organism group. The V4-V5 region of the prokaryotic 16S rRNA gene was amplified with primers 515F-Y and 926R^34^, and the fungal ITS2 region with ITS3ngsmix1to5 and ITS4ngsUni^35^. The V4 region of the protist 18S rRNA gene was amplified with V4_1f^36^ and TAReukREV3^37^, and a fragment of the nematode 18S rRNA gene with NF1 and 18Sr2b^38^. Sequencing was performed on an Illumina NextSeq platform (2 × 300 bp). Primer sequences and amplicon-specific PCR conditions are given in Table 2.

**Table 2.**
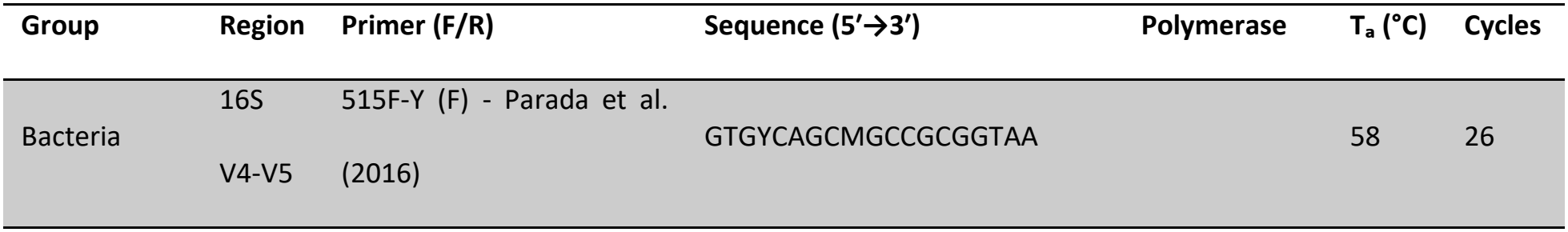
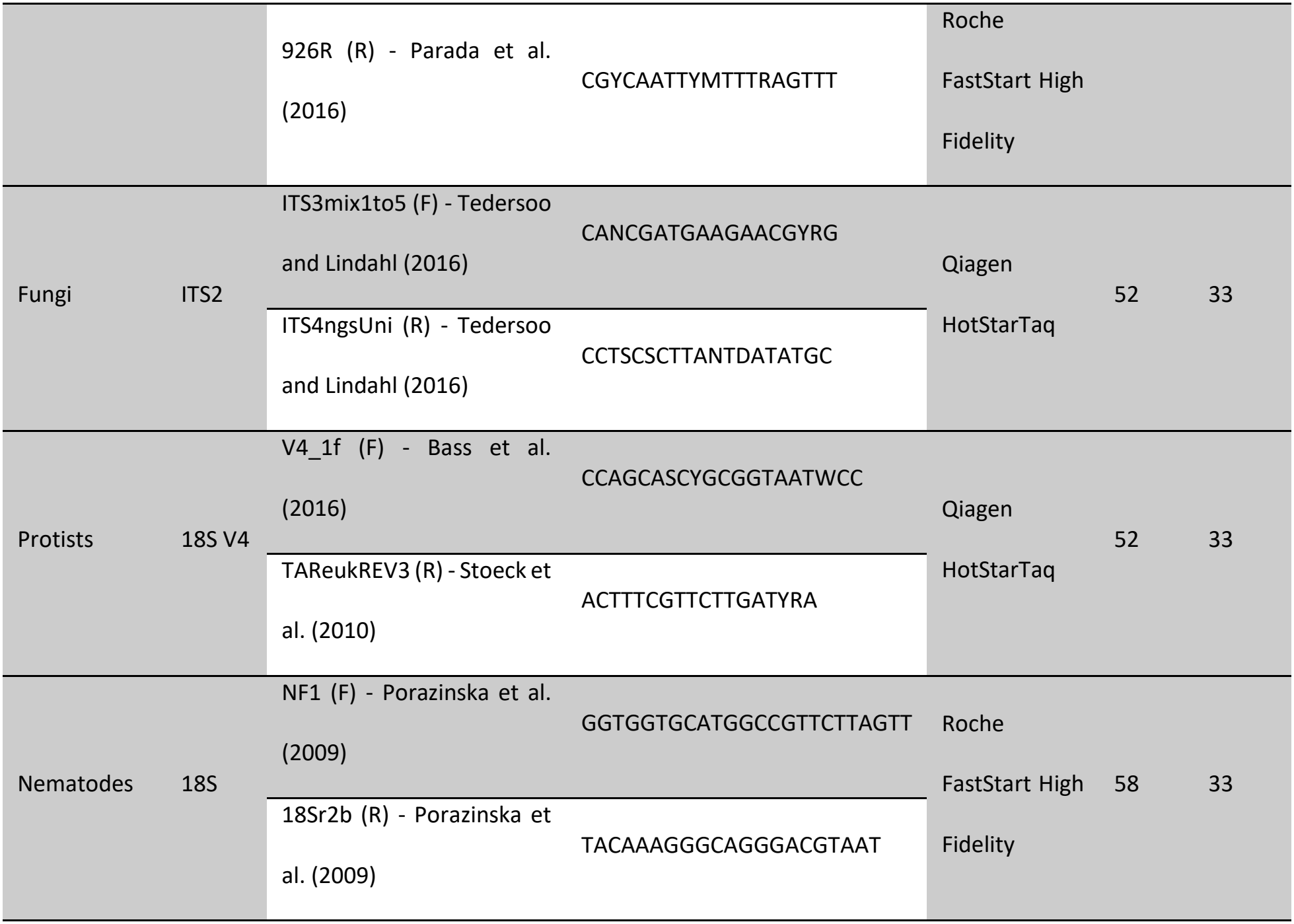
Target regions, primers, and PCR conditions for each organism group. All reactions were carried out in a 25 µL volume.

#### 2.6.1 Processing of amplicon data

Paired-end 16S rRNA, ITS, 18S rRNA, and NF1-18Sr2b amplicon reads were processed in R^18^ using DADA2 (Version 1.16)^44^. For the 16S and 18S datasets, reads were quality-filtered and trimmed with filterAndTrim(). Reads containing ambiguous bases were discarded (maxN = 0) and reads were truncated at 240 bp for the 16S forward reads and 200 bp for the 16S reverse reads, or at 240 bp for both 18S read directions. The first 19 bases of 16S forward reads and 20 bases of 16S reverse reads were removed; for 18S, 19 bases were removed from forward reads and 18 from reverse reads. A maximum expected-error threshold of 2 was applied to each read, and reads were truncated at the first base with a quality score of 2 or lower. After the filtering, denoising, merging, and chimera removal, an average of 15948 (16S), 23624 (ITS), 11583 (18S), and 69114 (Nematodes) were retained.

ITS reads were prefiltered to remove reads containing ambiguous bases. Primers were then removed from both read directions using Cutadapt, allowing up to two primer-removal rounds to accommodate primer sequences at either end of reads. The primers used were CANCGATGAAGAACGYRG (forward) and CCTSCSCTTANTDATATGC (reverse), together with their reverse complements. The primer-trimmed reads were filtered using DADA2 with no ambiguous bases permitted, a minimum read length of 50 bp, and a maximum expected-error threshold of 5 per read. Error models were learned for forward and reverse reads, and the reads were denoised and merged with DADA2 to infer amplicon sequence variants (ASVs). Chimeric sequences were identified and removed using the consensus method. The ASVs were assigned taxonomy using the following reference databases: SILVA v138.1^45,46^ for 16S, the UNITE general-release database dated 4 April 2024 for ITS, and PR2^47^ v5.1.1 for 18S. For 16S ASVs, species-rank taxonomy was assigned where possible using the AddSpecies() function and the silva v138.1 species assignment reference database. For the nematode sequencing, we used both the PR2^48^ v5.1.1 database and the NemaTaxa^48^ v1.0 database. We provide both taxonomies because PR2 provides broader taxonomic coverage, whereas NemaTaxa offers greater taxonomic resolution for nematodes.

Samples with fewer than 1,000 reads after processing were excluded. For the 16S dataset, sequences not annotated at Kingdom rank as “eukaryota” or “unknown” were retained, whereas for the ITS dataset reads assigned to Kingdom “Fungi” were kept. In the 18S dataset, ASVs annotated with domain “unknown” were removed. The remaining 18S ASVs were then divided into four datasets based on taxonomy: plants (Order “Embryophyceae”), fungi (Subdivision “Fungi”), animals (Subdivision “Metazoa”), and protists (all remaining ASVs).

### 2.7 Microarthropod extractions and counts

#### 2.7.1 Microarthropod extraction

Microarthropods were extracted from soil columns using the Berlese-Tullgren extraction method^49^. Briefly, intact soil cores were placed upside down in metal strainers with holes large enough for microarthropods to pass through. The strainers were placed in a multi-level metal rack, consisting of metal sheets with holes to accommodate the metal strainers. The tops of the strainers were covered with gauze, to avoid the escape of microarthropods. Underneath each metal strainer, plastic funnels were attached to designated spots of the racks. 60 ml plastic containers filled with 30ml of 80% ethanol and closed with a tailored handmade lid with a hole in the middle were attached to the bottom of the funnels, through the holes in the lids. The containers were labeled with the plot number of their matching soil core. Throughout the process, steps were taken to avoid cross-contamination of samples.

Inside the multi-level rack, heating mats set at 40° C were situated right above each metal sheet. The samples were left in this set-up for three weeks, during which the still-living microarthropods moved away from the heat-source and into the funnels, to end up in the 60 mL plastic containers filled with ethanol. Upon collection, the containers were carefully removed from the set-up, and the lids with holes were replaced with intact lids. The microarthropod samples were stored in 80% ethanol at room temperature.

#### 2.7.2 Microarthropod counts

Microarthropod samples were cleaned from plant debris and soil particles using the water-sugar-water filtration method by Lefors et al. (2018)^50^. In detail, the microarthropods suspended in 80% ethanol were poured onto a mesh sieve to separate them from the ethanol. Next, the microarthropods were transferred from the top of the sieve into 50 mL polypropylene tubes, and the final volume of each tube was adjusted to 45 mL with demineralized water. The tubes were gently mixed to resuspend the microarthropods and the soil debris and then centrifuged for 1 minute at 1500 rpm. The supernatant containing the microarthropods was poured onto the sieve, and the tubes were filled to 45 mL with a solution of 1.5M glucose solution. Again, the tubes were gently mixed, centrifuged for 1 minute at 1500 rpm and the supernatant poured onto the sieve. The sieve was rinsed with demineralized water to remove any residual glucose and the microarthropods were collected from the top of the sieve in their original labelled containers using 80% ethanol and a funnel. The samples were stored 80% ethanol at room temperature.

For one randomly selected plot in each arable field sampled, microarthropods in a sample were counted manually using a Leica M205C microscope and were morphologically classified into the following taxonomical groups: Collembola, Oribatida, Mesostigmata, Prostigmata, Astigmata, and juvenile mites according to Ross et al. (2026)^51^.

### 2.8 Enchytraeid extractions and counts

Enchytraeids were extracted from soil columns through a heat-based method similar to the Berlese-Tullgren extraction method^49^. The extraction apparatus consisted of a custom-made perforated wooden board position on an elevated surface, with funnels placed in the perforations. Each funnel was fitted with a piece of metallic gauze and rubber tubing attached to its outing. The rubber tubing was sealed with a screw-clamp. Each funnel was filled with tap water until the bottom of the gauze was submerged.

Within two weeks of sampling, enchytraeids soil samples were transferred from plastic bags into 200 ml glass jar, which were filled to capacity. Enchytraeids soil samples were placed onto square pieces of cotton gauze (approximately 18 cm x 18 cm), which were positioned on the plastic funnels. The funnels were then filled with tap water until the samples were submerged. The samples were heated using a heat mat set at 40° C and placed above the extraction apparatus. During the waiting period, the water in the funnels, together with the extracted enchytraeids, drained through the rubber tubing. After four hours, the heat mat was removed, the and the cotton gauze discarded. A 100 ml glass jar was placed underneath each rubber tube, the screw-clamps were released, and the water containing the extracted enchytraeids was collected in the jars. The samples were stored at 4° C for at least 24 hours to allow the enchytraeids to settle at the bottom of the jar. Next, the samples were concentrated at a volume of approximately 4 ml by removing the top layer of water by suction, while leaving the bottom layer containing enchytraeids undisturbed. The Enchytraeids were then counted with a Leica M205C microscope, fixed in 80% ethanol, and stored at 4° C.

### 2.9 Earthworm biomass

Earthworm ash-free dry biomass was determined gravimetrically^52^. In detail, earthworms were removed from 150 mL jars and briefly placed on tissue paper to remove excess ethanol before being transferred to pre-weighted porcelain crucibles. The crucibles were left in a fume hood for 1-2 h to allow residual ethanol to evaporate. The crucibles were then weighted to determine the earthworm biomass before drying. Next, crucibles were dried at 60 °C for 24-48 h and weighted to determine the earthworm dry biomass. Finally, the samples were incinerated in a muffle furnace at 500 °C for 4 h and weighted again. Earthworm biomass was calculated as the mass loss between dried and incinerated samples.

### 2.10 In-situ CO2, N2O, and CH4 gas fluxes

Concentrations of CH_4_, CO_2_ and N_2_O in the gas samples were measured using a gas chromatograph (GC, Thermo Scientific Trace 1300) connected with a TriPlus RSH Autosampler (Thermo Scientific), with CH_4_ and CO_2_ detected by a Flame Ionization Detector (FID) and N_2_O detected by an Electron Capture Detector (ECD), using N_2_ as carrier gas^53^. Two sets of RT-Q-Bond capillary columns (L 15 + 30 m, ID 0.53 mm, df 20 µm; Restek, Interscience) separated the different compounds. Concentrations in ppm were converted to absolute amount in molar quantities by applying the ideal gas law to the field conditions (pV = nRT), where the gas constant R = 8.31 J K^-1^ mol^-1^, chamber volume V = 35.34 dm^3^, and temperature corresponded to the internal temperature logger record. Ambient air pressure (p) was obtained from the nearest meteorological stations set by Royal Netherlands Meteorological Institute (KNMI) station corresponding to the sampling time. Gas fluxes were calculated from the linear change in molar concentration over time, normalized to the chamber surface area (0.071 m^2^).

### 2.11 Field management

Management information for each field was collected through interviews with the farmers, conducted either in person at the time of sampling or by phone, email, or Google Form at a later time. The questionnaires used for the interviews were revised in the third year of sampling to improve the clarity and wording of the existing questions and to incorporate additional questions. After the interviews, all answers were translated from Dutch to English, screened, characterized, and put into management categories (Table 3). Unknown answers were registered as “Not Applicable” (NA). Translation of the data was mainly performed using the Google Sheets translation function (Google Translate). The translated data was reviewed and checked manually by native speakers to ensure accuracy.

**Table 3.** Management variables.

| **Variable** | **Units** | **Description** |
|---|---|---|
| **Plot_Size** | Hectares | The size of the field |
| **Arable_Farming_Time** | Categorical | The amount of time the field was used as arable (longer or shorter than 10 years) |
| **Prior_Use_Arable** | Categorical (Yes/No) | Whether the field was used as arable field before |
| **Prior_Grassland** | Categorical (Yes/No) | Whether the field as used as grassland before |
| **Prior_Use_Orchard** | Categorical (Yes/No) | Whether the field was an orchard before |
| **Prior_Use_Forest** | Categorical (Yes/No) | Whether the field was a forest before |
| **Prior_Use_Sea** | Categorical (Yes/No) | Whether the field was a sea before |
| **Prior_Use_Fallow** | Categorical (Yes/No) | Whether the field was fallow before |
| **Crop_2023** | Categorical | What crop was grown on the field in 2023 |
| **Crop_2022** | Categorical | What crop was grown on the field in 2022 |
| **Crop_2021** | Categorical | What crop was grown on the field in 2021 |
| **Crop_2020** | Categorical | What crop was grown on the field in 2020 |
| **Crop_2019** | Categorical | What crop was grown on the field in 2019 |
| **Crop_2018** | Categorical | What crop was grown on the field in 2018 |
| **Crop_2017** | Categorical | What crop was grown on the field in 2017 |
| **Crop_Rotation_Count** | Count | The number of crops in the crop rotation scheme |
| **Dug_Crops** | Count | How many dug type crops were used (root vegetable, bulb vegetable, tuber vegetable) |
| **Planting_Time** | Date | The time of planting/sowing the crops |
| **Harvesting_Time** | Date | When the harvesting occurred |
| **Yield** | Tons per Hectare | The amount of crop yield |
| **Cover_crop/Green_Manure** | Categorical (Yes/No) | If cover crops or green manure were used |
| **CV/GM_Count** | Count | The number of cover crops or green manure used |
| **CV/GM_Grasses** | Categorical (Yes/No) | If the cover crop were grasses |
| **CV/GM_Legumes** | Categorical (Yes/No) | If the cover crop were legumes |
| **CV/GM_Brassicaceae** | Categorical (Yes/No) | If the cover crops were of the species Brassicaceae |
| **CV/GM_Non_Brassica_Broadleaf** | Categorical (Yes/No) | If the cover crops were non brassica broadleaf |
| **Mineral_fertilizer** | Categorical (Yes/No) | If mineral fertilizer was used |
| **Mineral_N** | Categorical (Yes/No) | If mineral nitrogen fertilizer was used |
| **Mineral_P** | Categorical (Yes/No) | If mineral phosphorus fertilizer was used |
| **Mineral_K** | Categorical (Yes/No) | If mineral potassium fertilizer was used |
| **Other_Mineral_Nutrients** | Categorical (Yes/No) | If other type of mineral nutrients were used |
| **Mineral_N_Amount** | Kilograms per Hectare per Year | The amount of mineral nitrogen fertilizer used |
| **Mineral_P_Amount** | Kilograms per Hectare per Year | The amount of mineral phosphorus fertilizer used |
| **Mineral_K_Amount** | Kilograms per Hectare per Year | The amount of mineral potassium fertilizer used |
| **Type_Mineral_Fertilizer** | Categorical | The type of mineral fertilizer used |
| **Organic_fertilizer** | Categorical (Yes/No) | If organic fertilizer was used |
| **Slurry** | Categorical (Yes/No) | If slurry was used |
| **Slurry_amount** | Kilograms per Hectare per Year | The amount of slurry used |
| **Solid_manure** | Categorical (Yes/No) | If solid manure was used |
| **Solid_manure_amount** | Kilograms per Hectare per Year | The amount of solid manure used |
| **Rough_manure** | Categorical (Yes/No) | If rough manure was used |
| **Rough_manure_amount** | Kilograms per Hectare per Year | The amount of rough manure used |
| **Mushroom_Compost** | Categorical (Yes/No) | If mushroom compost was used |
| **Mushroom_Compost_amount** | Kilograms per Hectare per Year | The amount of mushroom compost used |
| **Compost** | Categorical (Yes/No) | If compost was used |
| **Compost_amount** | Kilograms per Hectare per Year | The amount of compost used |
| **Bokashi** | Categorical (Yes/No) | If bokashi was used |
| **Bokashi_amount** | Kilograms per Hectare per Year | The amount of bokashi used |
| **Cattle_Manure** | Categorical (Yes/No) | If the manure was of cattle origin |
| **Poultry_Manure** | Categorical (Yes/No) | If the manure was of poultry origin |
| **Swine_Manure** | Categorical (Yes/No) | If the manure was of swine origin |
| **Sheep_Manure** | Categorical (Yes/No) | If the manure was of sheep origin |
| **Horse_Manure** | Categorical (Yes/No) | If the manure was of horse origin |
| **Goat_Manure** | Categorical (Yes/No) | If the manure was of goat origin |
| **Residue_Incorporation** | Categorical (Yes/No) | If harvest residues were incorporated into the soil |
| **Residue_Surface** | Categorical (Yes/No) | If harvest residues were left on the soil surface |
| **Total_N** | Kilograms per Hectare per Year | The amount of total nitrogen applied to the field |
| **Soil_Disturbance** | Categorical (Yes/No) | If the soil was disturbed due to ploughing, sowing, harvesting |
| **Ploughing_Ploegen** | Categorical (Yes/No) | If ploughing was applied on the field |
| **Ploughing_Frequency** | Times per Year | The frequency of ploughing |
| **Ecoplow** | Categorical (Yes/No) | If the ecoplow was used |
| **Ecoplow_Frequency** | Times per Year | The frequency of using an ecoplow |
| **Digging_Spitten** | Categorical (Yes/No) | If digging (*Dutch: spitten*) was done in the field |
| **Digging_Frequency** | Times per Year | The frequency of digging (*Dutch: spitten*) in the field |
| **Tilling_Frezen** | Categorical (Yes/No) | If tilling (frezen) was done in the field |
| **Tilling_Frequency** | Times per Year | The frequency of tilling (*Dutch: frezen*) in the field |
| **Cultivator** | Categorical (Yes/No) | If the cultivator was used in the field |
| **Cultivator_Frequency** | Times per Year | The frequency of using the cultivator in the field |
| **Non_Inversion_Tillage_NKG** | Categorical (Yes/No) | If the non-inversion tillage machine was used in the field |
| **NKG_Frequency** | Times per Year | The frequency of using the non-inversion tillage machine |
| **Harrowing_Eggen** | Categorical (Yes/No) | If harrowing (*Dutch: eggen*) was done in the field |
| **Harrowing_Frequency** | Times per Year | The frequency of harrowing (*Dutch: eggen*) in the field |
| **Subsoiling_Woelen** | Categorical (Yes/No) | If subsoiling (*Dutch: woelen*) was done in the field |
| **Subsoiling_Frequency** | Times per Year | The frequency of (*Dutch: woelen*) done in the field |
| **Hoeing_Schoffelen** | Categorical (Yes/No) | If hoeing (*Dutch: schoffelen*) was done in the field |
| **Hoeing_Frequency** | Times per Year | The frequency of hoeing (*Dutch: schoffelen*) in the field |
| **Hilling_Aanaarden** | Categorical (Yes/No) | If hilling (*Dutch: aanaarden*) was applied in the field |
| **Hilling_Frequency** | Times per Year | The frequeny of hilling (*Dutch: aanaarden*) in the field |
| **Disturbance_Maximum_depth** | Centimeters | The maximum disturbance depth in the field |
| **Last_Disturbance_Date** | Date | The most recent date of soil disturbance |
| **Months_Since_Disturbance** | Count | Number of months between last time soil was disturbed and sampling moment |
| **Soil_Compaction** | Categorical (Yes/No) | If soil compaction in the field is a problem |
| **Measures_Soil_Compaction** | Categorical (Yes/No) | If measures are taken to cope with soil compaction |
| **Low_Tire_Pressure** | Categorical (Yes/No) | If a low tire pressure is used as measure to cope with soil compaction |
| **Lighter_Machine** | Categorical (Yes/No) | If lighter machines are used as measure to cope with soil compaction |
| **Fix_Driving_Tracks** | Categorical (Yes/No) | If fixed driving tracks are used as measure to cope with soil compaction |
| **Minimize_WetWinter_Operations** | Categorical (Yes/No) | If operations during wet weather conditions are minimized as measure to cope with soil compaction |
| **Drainage** | Categorical (Yes/No) | If drainage is applied in the field |
| **Irrigation** | Categorical (Yes/No) | If irrigation is applied in the field |
| **Groundwater_Depth_Summer** | Meters | The ground water depth level in summer conditions |
| **Crop_Protection** | Categorical (Yes/No) | If crop protection is being used in the field |
| **Insecticides** | Categorical (Yes/No) | If insecticides are being used |
| **Herbicides** | Categorical (Yes/No) | If herbicides are being used |
| **Fungicides** | Categorical (Yes/No) | If fungicides are being used |
| **Nematicides** | Categorical (Yes/No) | If nematicides are being used |
| **Inocula_Additives** | Categorical (Yes/No) | If inocula additives are being applied in the field |
| **Liming** | Categorical (Yes/No) | If liming is applied in the field |
| **Liming_Frequency** | Times per 10 Years | The number of times per 10 years that the field is limed |
| **Liming_Amount** | Kilograms per Hectare per Year | The amount of lime used |
| **Nitrification_Inhibitors** | Categorical (Yes/No) | If nitrification inhibitors are being applied in the field |
| **Biodiversity_Measures** | Categorical (Yes/No) | If measures are taken to promote the biodiversity |
| **Crop_Diversification** | Categorical (Yes/No) | If crop diversification is one of the measures to promote biodiversity |
| **Flower_strips** | Categorical (Yes/No) | If using flower strips is one of the measures to promote biodiversity |
| **Hedgelaying** | Categorical (Yes/No) | If hedgelaying is one of the measures to promote biodiversity |
| **Tree_Shrub_Strips** | Categorical (Yes/No) | If three shrub strips are one of the measures to promote biodiversity |
| **Grassland_Farming_Time** | Years | The amount of time the field was used as grassland (longer or shorter than 10 years) |
| **Prior_Fertilization** | Categorical (Yes/No) | Whether the field has received fertilizer at any time preceding the 10 years before sampling |
| **Prior_Ploughing** | Categorical (Yes/No) | Whether the field has been ploughed at any time preceding the 10 years before sampling |
| **Prior_Grazing** | Categorical (Yes/No) | Whether the field has been grazed at any time preceding the 10 years before sampling |
| **Prior_Arable** | Categorical (Yes/No) | Whether the field has been an arable field preceding the 10 years before sampling |
| **Prior_Production_Grassland** | Categorical (Yes/No) | Whether the field has been a conventional production grassland field preceding the 10 years before sampling |
| **Permanent** | Categorical (Yes/No) | Whether the field has been a permanent grassland field preceding the 10 years before sampling |
| **Crop_Rotation** | Categorical (Yes/No) | The number of crops in the crop rotation scheme |
| **Amount_Plant_Species** | Count | The amount of plant species grown in the field |
| **Ryegrass** | Categorical (Yes/No) | Whether ryegrass is grown |
| **Clover** | Categorical (Yes/No) | Whether clover species are grown |
| **First_Cut** | Month | The month when the first mowing event happened the sampling year |
| **Reseeding** | Categorical (Yes/No) | Whether the field has been reseeded |
| **Reseeding_Time** | Date | The date when the field was reseeded |
| **Mowing_Frequency** | Times per Year | The times per year the field was mowed |
| **Edge_Management_Diff** | Categorical (Yes/No) | Whether edge management differs from the management of the rest of the field |
| **Mowed_Later** | Categorical (Yes/No) | If mowing is delayed as a measure to promote biodiversity |
| **Grazing** | Categorical (Yes/No) | If grazing occurs in the field |
| **Grazing_Frequency** | Times per Year | The times per year that grazing occurs in the field |
| **Cattle** | Categorical (Yes/No) | If cattle graze the field |
| **Pig** | Categorical (Yes/No) | If pigs graze the field |
| **Horse** | Categorical (Yes/No) | If horses graze the field |
| **Sheep** | Categorical (Yes/No) | If sheep graze the field |
| **Goat** | Categorical (Yes/No) | If goats graze the field |
| **Poultry** | Categorical (Yes/No) | If poultry graze the field |
| **Deer** | Categorical (Yes/No) | If deer graze the field |
| **Animal_density** | Animals per Hectare | The number of animals grazing the field |
| **Livestock_Unit** | Livestock Units per Hectare | The livestock unit |
| **Livestock_Unit\*Grazing_Frequency** | Categorical (Yes/No) | The livestock unit times grazing frequency |
| **Supplementary_Feeding** | Categorical (Yes/No) | If grazers were given supplementary feeding |

For all fields, the management variables describe fertilization, including the use, type, and amount of mineral fertilizer and organic fertilizer, together with the animal origin of manure and the total N input. Management variables also included whether compaction was considered a problem by the farmer and the measures applied to prevent it. Further variables describe drainage, irrigation, crop protection, the use of inocula or other soil additives, liming, nitrification inhibitors, and measures to improve biodiversity. For arable fields, land-use history describes the time under arable farming and the prior use of the field. Crop history records the crop grown in each year from 2017 to 2023, from which the number of crops in the rotation were derived. When it was not possible to get the crop history for one or more years from the farmer, this information was recovered from the Boer&Bunder platform (boerenbunder.nl), a platform that visualizes public agricultural open data for individual fields in the Netherlands. The crop types were grouped into broader categories (Graminoid, Legume, Brassicaceae, Broadleaf non-brassica, Root Vegetable, Bulb vegetable, Tuber vegetable, Flower, Fruit, Vegetable, and Other; Table 4). Wheat and Maize were kept as individual categories due to the high number of fields where these crops were present. Cover crops and green manures were recorded by presence, number, and plant functional group. Crop residues were recorded as incorporated into the soil or left on the surface. Soil disturbance includes the occurrence and frequency of each tillage operation, the maximum disturbance depth, and the date of the last disturbance before sampling. For grasslands, the management variables describe the time under grassland and its prior management, whether the grassland was permanent or part of a crop rotation, species composition, reseeding, mowing, and grazing. Across the dataset, depending on the practice, variables were recorded as presence/absence, counts, frequencies, amounts, or categories. When farmers provided a range (eg. 2-3 months) as an answer, this was transformed into the mean value of this range (eg “2-3 months” = “2.5 months”). The detailed description of each variable is given in Table 3.

**Table 4.**
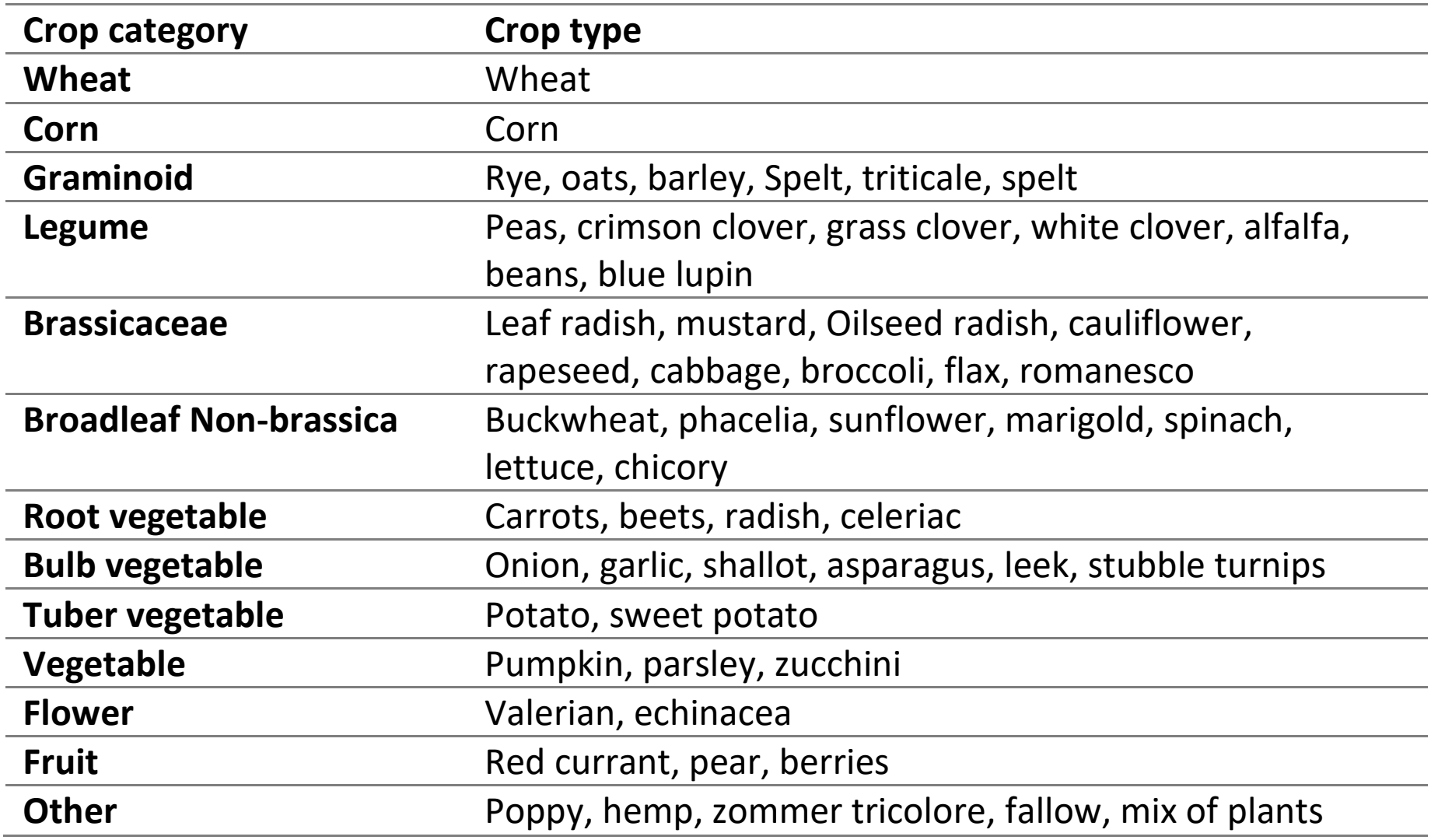
Grouping of crop types into crop categories.

| **Crop category** | **Crop type** |
|---|---|
| **Wheat** | Wheat |
| **Corn** | Corn |
| **Graminoid** | Rye, oats, barley, Spelt, triticale, spelt |
| **Legume** | Peas, crimson clover, grass clover, white clover, alfalfa, beans, blue lupin |
| **Brassicaceae** | Leaf radish, mustard, Oilseed radish, cauliflower, rapeseed, cabbage, broccoli, flax, romanesco |
| **Broadleaf Non-brassica** | Buckwheat, phacelia, sunflower, marigold, spinach, lettuce, chicory |
| **Root vegetable** | Carrots, beets, radish, celeriac |
| **Bulb vegetable** | Onion, garlic, shallot, asparagus, leek, stubble turnips |
| **Tuber vegetable** | Potato, sweet potato |
| **Vegetable** | Pumpkin, parsley, zucchini |
| **Flower** | Valerian, echinacea |
| **Fruit** | Red currant, pear, berries |
| **Other** | Poppy, hemp, zommer tricolore, fallow, mix of plants |

Some variables (e.g., total N and organic carbon (OC) input, number of crops in the rotation, livestock unit and livestock units weighted by grazing frequency) were calculated from the reported answers. Total N input was calculated as the sum of N supplied by mineral and organic fertilizers. For mineral fertilizer, N input was calculated by multiplying the applied fertilizer mass by the corresponding N mass fraction, depending on the fertilizer type. For organic fertilizers, application rates reported on a volumetric basis (m³ ha⁻¹) were converted to mass-based rates (kg ha⁻¹) using fertilizer type-specific reference densities^54,55^ (Verstraten et al., 2026, Table 1-5). The corresponding N input was then estimated based on the reference N concentrations of each organic fertilizer type^54,55^. If manure was applied but the animal origin was not specified, the manure was assumed to come from cattle. OC input was calculated by multiplying the mass-based rates (kg ha⁻¹) of organic fertilizers by the estimated reference organic matter concentrations of each organic fertilizer types (ref: same as N) and converting organic matter to organic carbon using the conversion factor of 0.58^56^. For grasslands, livestock unit (LU) was calculated by multiplying the animal density (number of animals ha⁻¹) by the livestock unit coefficients of the type of animal^57^. Thereafter, livestock unit weighted by grazing frequency was calculated by dividing livestock unit (LU) by grazing frequency (months year⁻¹). Grassland vegetation diversity was estimated based on visual presence of grasses and herbs in pictures taken of plots at the time of sampling and categorized into three groups. These estimates were made at the field level, using images of all three plots in the field. When only grasses and no herbs were present, “No” was assigned to the field, when fewer than five plant species were present, of which at least one herb, “Maybe” was assigned to the field, and when five or more species were present, with multiple herbs, “Yes” was assigned to the field.

## Data record

The datasets generated and analyzed during this study consist of two primary components: a comprehensive observational matrix and processed amplicon sequencing datasets. Currently, the data is not yet publicly available; upon acceptance of this manuscript for publication in a peer-reviewed journal, the complete dataset will be deposited in a Figshare repository, and a persistent link will be provided. Raw sequencing reads will be submitted separately to the European Nucleotide Archive (ENA), and the corresponding accession details will be provided once assigned.

The observational data are aggregated into a single matrix (Excel format, 957 rows by 432 columns). This matrix integrates plot-level identifiers and metadata, soil physical, chemical, and biological measurements, and field management information. The sequencing data comprise processed 16S, ITS, and 18S rRNA datasets, as well as nematode-specific 18S sequences. Each sequencing dataset is provided as paired tab-separated text files (.txt): one containing taxonomy assignments and one containing the corresponding ASV (Amplicon Sequence Variant) read count matrix. The 18S data is subdivided into separate text files based on taxonomic groups: protists, animals, plants, and fungi.

## Technical validation

### Field sampling

During sampling, each field was assigned a unique identification code “SPXXX” (e.g SP001, SP002) and each plot was assigned a corresponding identification code “OHMXXX” (e.g OHM001, OHM002). These identification codes were consistently used during field sampling and all laboratory analysis, allowing all samples and measurement to be traced back to their respective plots and fields. Field data was recorded on paper forms, including date, time, personnel involved in sampling, weather conditions, and the code of equipment used such as bulk density rings. Each form contained pre-printed labels with the plot identification code to ensure sample identification. All samples’ bags were labelled with the plot identification code, project name, and date (month and year). To minimize the risk of cross-contamination between plot and fields, all sampling equipment were cleaned with 70% ethanol between sampling locations.

### Laboratory quality control

All laboratory analysis were carried out according to established standard operating procedure at the Netherlands Institute for Ecology (NIOO-KNAW) in Wageningen, the Netherlands. Analytical quality control procedures were tailored to each measurement and included reagent blanks, reference soils, internal standards and replicate analyses. Wageningen Evaluating Programmes for Analytical Laboratories (WEPAL) supplied the reference soil ISE 974 until January 2024, after which it was replaced by ISE 853. During all chemical extractions, including PLFA, calcium chloride, and ammonium oxalate extraction, a total of two extraction blanks were included per batch, one at the beginning and one at the end. These blanks were used to identify potential contamination from reagents, extraction equipment, and sample handling. During PLFA extraction, Bligh and Dyer solution recovery is calculated to quantify the loss of solvent and therefore estimate the soil mass represented by the final extract. This allows PLFA concentration to be normalized to soil mass and ensure comparability between samples.

Protocols to monitor instrumental performance and reproducibility were tailored to each instrument. For the elemental analyser and ICP-OES, a WEPAL reference soil sample was included in each run. In addition, internal standards and blank samples were included periodically to monitor background signals and detect potential contamination. Specifically, for the elemental analyzer one blank sample without oxygen is run at the beginning of each run to measure the background signal of the system, followed by blank sample with oxygen to measure potential residual contaminants. Either nicotinamide, aspartic acid, acetanilide or sulfanilamide were analyzed every twenty-four samples as quality control. For ICP-OES, a multielement standard series with increasing concentration was measured at the beginning of each run to establish the calibration curve. High and low concentration standards were then analyzed to test the calibration, while a mid-range calibration standard and a blank were measured every twelve samples. Additionally, scandium (Sc) and yttrium (Y) were used as internal standards and measured in every sample to monitor changes in detection. All samples were measured in three technical replicates, and the result was calculated as mean of the three measurements. Results were manually inspected, and outliers or animalities due technical failures were identified and corrected.

For GC-FID analyses of PLFA, three previously measured samples were re-analysed in each run, FAME and BAME were used internal standards, and a blank was analyzed every ten samples. For GC-FID/ECD analysis of gas measurements, every batch of field samples included two air blanks and a zero blank, consisting of gas vials filled with ambient air and N_2_ gas, respectively. Two air blanks were performed to ensure possible contaminants were flushed out, and the system worked properly. Zero blank was set to perform as part of the calibration curve intercepting at 0 concentration. Gas concentrations were quantified against multi-point calibration curves prepared from a serial dilution of mixed gases with known concentrations (1000 ppbv N_2_O, 2000 ppbv CH_4_, 2000 ppmv CO_2_). And for each batch, two sets of standards were measured before sample measurements and one set afterward. Calibration curves were constructed using the mean value of three standard sets. A quality control (QC) standard containing 300 ppb N_2_O, 600 ppb CH_4_, and 600 ppm CO_2_ was measured for every 40 samples to monitor potential instrumental drift throughout the analysis. Gas fluxes were calculated from the slopes of linear regressions of gas concentrations against time. Linear regressions with bad quality were treated as “Not Applicable” (NA). Slopes that were not statistically significant (p > 0.05) were treated as zero.

Particle-size distribution analysis included the measurement of a WEPAL reference soils at the beginning and at the end of each batch. In addition, each sample was measured in triplicates, with replicate quality was evaluated following the Malvern 5-3-5 rule, meaning that measurements were considered acceptable only with the relative standard deviation (RSD) of the three replicate was below 5% for D10, 3% for D50, and 5% for D90. D10, D50, and D90 represent the particle size (µm) at which 10%, 50%, and 90% of the sample has a size equal to or smaller than this size respectively If the RSD values were below this minimum, the samples were re-analyzed, with a maximum of three repeats. Samples that still failed to meet the criteria after these attempts were assigned an “Not Applicable” (NA) value.

DNA concentration and purity of all soil and nematode DNA extracts were measured on a NanoDrop One spectrophotometer (Thermo Scientific, Waltham, USA). Soil DNA concentrations ranged from 2.3 to 1016.6 ng µL⁻¹ (median 139.0 ng µL⁻¹), with A260/280 ratios between 1.68 and 1.97 and a median A260/230 ratio of 1.43. Nematode DNA concentrations ranged from 5.5 to 636.4 ng µL⁻¹ (median 102.7 ng µL⁻¹), with median A260/280 and A260/230 ratios of 1.44 and 0.69, respectively. To assess contamination and technical bias during library preparation and sequencing, each 96-well plate sent for sequencing included one extraction blank (a DNA extraction performed without soil) and one mock community. Extraction blanks yielded DNA concentrations of 2.1-3.5 ng µL⁻¹, close to the detection limit of the spectrophotometer. Three extraction blanks were also included in the nematode DNA isolation (0.9-2.9 ng µL⁻¹). As a mock community, the ZymoBIOMICS Microbial Community DNA Standard II (Zymo Research, D6311) was included. This standard contains genomic DNA of eight bacterial strains (three Gram-negative and five Gram-positive) and two yeast strains and allows the assessment of detection limits and of biases introduced during library preparation and sequencing.

## Data management

The primary source files containing experimental data were transcribed into standardized spreadsheets by the researchers who conducted the experiments. Each measurement was linked to three identifiers: Field ID, Plot ID, and Replicate ID, which identify the field from which the sample was collected, the plot within that field, and the replicate measurement, respectively. To preserve traceability to the original data, each spreadsheet also recorded the source file, its location, and the person who performed the experiment. An “Include” column indicated whether a measurement was considered valid for inclusion in the final dataset, while a “Remarks” column documented any unusual observations made during the experiment. These records allow potential outliers to be traced back to their experimental context.

Each spreadsheet was visually reviewed for potential outliers using a range of graphical summaries. Potentially anomalous values or unlikely combinations of values were then discussed iteratively with the researchers who had transcribed the data and conducted the experiments. Where necessary, the original records and experimental context were checked, and identified errors were corrected in consultation with the researchers. For irregularities of field management data, farmers were contacted, where possible, to request clarification of the reported information. When clarification could not be obtained, either because the farmers did not respond or did not remember, the data were marked as “Not Applicable” (NA).

A reproducible R workflow harmonized the spreadsheets before integrating them into the final data matrix. For each dataset, the script standardized missing-value codes, removed spaces from identifiers, excluded measurements marked Include = “N”, removed administrative metadata, and standardized selected variable names and data types. The three replicate measurements of soil texture fractions were averaged by plot. The harmonized datasets were then combined by matching records on Field_ID and Plot_ID. This final data matrix contains soil classifications, sampling dates and start times, field conditions, electrical conductivity, soil pH, moisture, organic matter, texture, bulk density, water-holding capacity, total, organic and inorganic carbon, total nitrogen, plant available elements, and oxalate-extractable iron and aluminum, PLFA profiles, earthworm, nematode, enchytraeids and microarthropod counts, and public data from SoilGrids, WorldClim, NDVI, and BRP parcel records.

## Notes

### Competing Interest Statement

The authors have declared no competing interest.

## References

1. Badraoui, M., et al. Status of the World’s Soil Resources Report. JRC Publications Repository https://publications.jrc.ec.europa.eu/repository/handle/JRC96591 (2015).

2. Zwetsloot, M. J. et al. Soil multifunctionality: Synergies and trade-offs across European climatic zones and land uses. Eur. J. Soil Sci. 72, 1640–1654 (2021).

3. Creamer, R. E., Barel, J. M., Bongiorno, G. & Zwetsloot, M. J. The life of soils: Integrating the who and how of multifunctionality. Soil Biol. Biochem. 166, 108561 (2022).

4. Tsiafouli, M. A. et al. Intensive agriculture reduces soil biodiversity across Europe. Glob. Change Biol. 21, 973–985 (2015).

5. Betancur-Corredor, B., Zaitsev, A. & Russell, D. J. Agricultural land use leads to lower taxonomic richness of nematodes, springtails, and mites in a global meta-analysis. Geoderma 463, 117561 (2025).

6. De Vries, F. T. et al. Soil food web properties explain ecosystem services across European land use systems. Proc. Natl. Acad. Sci. U. S. A. 110, 14296–14301 (2013).

7. Reinsch, T., Loges, R., Kluß, C. & Taube, F. Effect of grassland ploughing and reseeding on CO2 emissions and soil carbon stocks. Agric. Ecosyst. Environ. 265, 374–383 (2018).

8. European Commission. Directive (EU) 2025/2360 of the European Parliament and of the Council of 12 November 2025 on Soil Monitoring and Resilience (Soil Monitoring Law). (2025).

9. Bardgett, R. D. & Van Der Putten, W. H. Belowground biodiversity and ecosystem functioning. Nature 515, 505–511 (2014).

10. Vos, M., Wolf, A. B., Jennings, S. J. & Kowalchuk, G. A. Micro-scale determinants of bacterial diversity in soil. FEMS Microbiol. Rev. 37, 936–954 (2013).

11. Hartemink, A. E. & Sonneveld, M. P. W. Soil maps of The Netherlands. Geoderma 204-205, 1–9 (2013).

12. Köninger, J. et al. Ecosystem type drives soil eukaryotic diversity and composition in Europe. Glob. Change Biol. 29, 5706–5719 (2023).

13. van Rijssel, S. Q. et al. Soil microbial diversity and community composition during conversion from conventional to organic agriculture. Mol. Ecol. 31, 4017–4030 (2022).

14. Poggio, L. et al. SoilGrids 2.0: producing soil information for the globe with quantified spatial uncertainty. SOIL 7, 217–240 (2021).

15. Trabucco, A. & Zomer, R. Global Aridity Index and Potential Evapotranspiration (ET0) Climate Database v2. (2019).

16. Fick, S. E. & Hijmans, R. J. WorldClim 2: new 1-km spatial resolution climate surfaces for global land areas. Int. J. Climatol. 37, 4302–4315 (2017).

17. Jarvis, A., Reuter, H. I., Nelson, A. & Guevara, E. Hole-filled seamless SRTM data, International Centre for Tropical Agriculture (CIAT). (2008).

18. R Core Team. R: A Language and Environment for Statistical Computing. (2025).

19. Bivand, R. & Rundel, C. rgeos: Interface to Geometry Engine – Open Source (’GEOS’). (2023).

20. Hijmans, R. J. raster: Geographic Data Analysis and Modeling. (2025).

21. Oksanen, J. et al. vegan: Community Ecology Package. (2012).

22. Pebesma, E. & Bivand, R. sp: Classes and Methods for Spatial Data. (2005).

23. Öhlinger, R. & Kandeler, E. Methods in Soil Physics. in Methods in Soil Biology (eds Schinner, F., Öhlinger, R., Kandeler, E. & Margesin, R.) 385–395 (Springer, Berlin, Heidelberg, 1996). doi:10.1007/978-3-642-60966-4_28.

24. Houba, V. J. G., Novozamsky, I. & Temminghoff, E. Soil analysis procedures – Extraction with 0,01 M CaCl2 (Soil and Plant Analysis, Part 5A; syllabus J100). in (Landbouwuniversiteit Wageningen, Department of Soil Science and Plant Nutrition, 1997).

25. Darke, A. K. & Walbridge, M. R. Estimating non-crystalline and crystalline aluminum and iron by selective dissolution in a riparian forest soil. Commun. Soil Sci. Plant Anal. 25, 2089–2101 (1994).

26. Fonnesbeck, B. B., Boettinger, J. L. & Lawley, J. R. Improving a Simple Pressure-Calcimeter Method for Inorganic Carbon Analysis. Soil Sci. Soc. Am. J. 77, 1553–1562 (2013).

27. Batjes, N. H. & Van Oostrum, A. J. M. World Soil Information Service (WoSIS): Procedures for Standardizing Soil Analytical Method Descriptions. (ISRIC World Soil Information, 2023).

28. Koorneef, G. J. et al. Quantifying organic carbon in particulate and mineral-associated fractions of calcareous soils – A method comparison. Geoderma 436, (2023).

29. Bieganowski, A. et al. Laser diffractometry in the measurements of soil and sediment particle size distribution. Adv. Agron. 151, 215–279 (2018).

30. Makó, A. et al. Pedotransfer functions for converting laser diffraction particle-size data to conventional values. Eur. J. Soil Sci. 68, 769–782 (2017).

31. Moeys, J. soiltexture: Functions for Soil Texture Plot, Classification and Transformation. (2024) doi:10.32614/CRAN.package.soiltexture.

32. Bligh, E. G. & Dyer, W. J. A rapid method of total lipid extraction and purification. Can. J. Biochem. Physiol. 37, 911–917 (1959).

33. Oostenbrink, M. Estimating nematode populations by some selected methods. Nematology 85–102 (1960).

34. Parada, A. E., Needham, D. M. & Fuhrman, J. A. Every base matters: assessing small subunit rRNA primers for marine microbiomes with mock communities, time series and global field samples. Environ. Microbiol. 18, 1403–1414 (2016).

35. Tedersoo, L. & Lindahl, B. Fungal identification biases in microbiome projects. Environ. Microbiol. Rep. 8, 774–779 (2016).

36. Bass, D. et al. Coprophilic amoebae and flagellates, including Guttulinopsis, Rosculus and Helkesimastix, characterise a divergent and diverse rhizarian radiation and contribute to a large diversity of faecal-associated protists. Environ. Microbiol. 18, 1604–1619 (2016).

37. Stoeck, T. et al. Multiple marker parallel tag environmental DNA sequencing reveals a highly complex eukaryotic community in marine anoxic water. Mol. Ecol. 19, 21–31 (2010).

38. Porazinska, D. L. et al. Evaluating high-throughput sequencing as a method for metagenomic analysis of nematode diversity. Mol. Ecol. Resour. 9, 1439–1450 (2009).

39. Parada, A. E., Needham, D. M. & Fuhrman, J. A. Every base matters: assessing small subunit rRNA primers for marine microbiomes with mock communities, time series and global field samples. Environ. Microbiol. 18, 1403–1414 (2016).

40. Tedersoo, L. & Lindahl, B. Fungal identification biases in microbiome projects. Environ. Microbiol. Rep. 8, 774–779 (2016).

41. Bass, D. et al. Coprophilic amoebae and flagellates, including Guttulinopsis, Rosculus and Helkesimastix, characterise a divergent and diverse rhizarian radiation and contribute to a large diversity of faecal-associated protists. Environ. Microbiol. 18, 1604–1619 (2016).

42. Stoeck, T. et al. Multiple marker parallel tag environmental DNA sequencing reveals a highly complex eukaryotic community in marine anoxic water. Mol. Ecol. 19, 21–31 (2010).

43. Porazinska, D. L. et al. Evaluating high-throughput sequencing as a method for metagenomic analysis of nematode diversity. Mol. Ecol. Resour. 9, 1439–1450 (2009).

44. Callahan, B. J. et al. DADA2: High-resolution sample inference from Illumina amplicon data. Nat. Methods 13, 581–583 (2016).

45. Quast, C. et al. The SILVA ribosomal RNA gene database project: Improved data processing and web-based tools. Nucleic Acids Res. 41, 590–596 (2013).

46. McLaren, M. R. & Callahan, B. J. Silva 138.1 prokaryotic SSU taxonomic training data formatted for DADA2. (2021) doi:10.5281/zenodo.4587955.

47. Guillou, L. et al. The Protist Ribosomal Reference database (PR2): a catalog of unicellular eukaryote Small Sub-Unit rRNA sequences with curated taxonomy. Nucleic Acids Res. 41, D597–D604 (2013).

48. Baker, H. V. et al. NemaTaxa: A New Taxonomic Database for Analysis of Nematode Community Data. Phytobiomes J. 7, 385–391 (2023).

49. Kamczyc, J. et al. An alternative, portable method for extracting microarthropods from forest soil. Acta Oecologica 109, 103655 (2020).

50. LeFors, J. A., Johnson, D. T., Kirkpatrick, T., Woodruff, T. & Moraes, G. J. de. A two step centrifugation method with water and sucrose to separate mites from raw extracts of tullgren funnels. Syst. Appl. Acarol. 860–867 (2018) doi:10.11158/saa.23.5.6.

51. Ross, G. M., van der Putten, W. H., Kopke, A., Briones, M. J. I. & Lejoly, J. Soil Health Assessment and Re-Evaluation (SHARE) protocols handbook: SOB4ES Guidelines for standardised physical, chemical and biological sampling. https://doi.org/10.57870/7sz2-wd59 (2026) doi:10.57870/7sz2-wd59.

52. Hale, C. M., Reich, P. B. & Frelich, L. E. Allometric equations for estimation of ash-free dry mass from length measurements for selected European earthworm species (Lumbricidae) in the western Great Lakes region. Am. Midl. Nat. 179–185 (2004).

53. van den Bergh, S. G., et al. Soil aggregate stability governs field greenhouse gas fluxes in agricultural soils. Soil Biol. Biochem. 191, 109354 (2024).

54. Vermeij, I. et al. Handboek melkveehouderij 2023-2024. https://research.wur.nl/en/publications/8f6ac4b8-ced0-40eb-8c94-4134e982f560 (2024) doi:10.18174/652519.

55. Pijlman, J., Monteny, G.-J. & de Wit, J. Strooiselstalsystemen: ammoniak en andere emissies, dierwelzijn en mestkwaliteit.

56. Van Bemmelen, J. M. Über die Bestimmung des Wassers, des Humus, des Schwefels, der in den colloïdalen Silikaten gebundenen Kieselsäure, des Mangans usw im Ackerboden. Landwirthschaftlichen Vers.-Station. 37, e290 (1890).

57. Eurostat. Livestock unit (LSU). Statistics Explained https://ec.europa.eu/eurostat/statistics-explained/index.php?title=Glossary:Livestock_unit_(LSU).

